# Multiplexed Quantum Imaging of NV Nanodiamonds with a Light Sheet Microscope

**DOI:** 10.64898/2026.12.14.773735

**Authors:** Mohammad Zaffar, Dallin Richards, Juan Sebastian Aguiar-Castrillon, Nathaniel Bowman, Saroj Baral, Chuanwei Zhang, Chong Zu, Yingying Fan, Jing Liu, Shengwang Du

## Abstract

Fluorescent nanodiamonds containing nitrogen-vacancy (NV) centers enable magnetic-field and temperature sensing through optically detected magnetic resonance (ODMR). Resolving and interrogating multiple NV nanodiamonds within a cell requires both optical sectioning and parallel spectral acquisition. Here, we combine line Bessel light-sheet illumination with camera-based ODMR to localize individual nanodiamonds in three dimensions and acquire their spectra in parallel within an optical section. Compared with wide-field illumination under matched acquisition conditions, light-sheet illumination enhances the axial resolution and improves the sensitivity of the ODMR sensing. We demonstrated magnetic sensing by measuring field-dependent Zeeman splitting and tracked chamber-induced temperature changes through shifts in the NV zero-field splitting in both cell-free nanodiamonds and nanodiamonds internalized by live U2OS cells. By linking particle-resolved ODMR spectra to 3D probe locations, this approach provides a path toward spatially resolved magnetometry and thermometry in living cells.

## Introduction

Among most quantum emitters, the nitrogen-vacancy (NV) center in diamond stands out due to its exceptional and unique capabilities in quantum optics, quantum computer, and quantum sensing^1-2^. The fluorescence of the NV centers is sensitive to its spin states, enabling the optically detected magnetic resonance (ODMR) that provides an optical means of probing spin transitions under the microwave^3^. The resonance frequencies are very sensitive to the local magnetic field and temperature, making the bulk-diamond or nanodiamond-based NV center an excellent probe for the ultra-weak electromagnetic field^2, 4^. Particularly, over the past decade, the application of NV nanodiamonds as a biosensor in biomedical applications has emerged in cells and live animals^5^. Early studies demonstrated intracellular thermometry in living cells^6^, and subsequent work used nanodiamond sensors to monitor thermogenic responses in Caenorhabditis elegans^7^. Diamond-based magnetometry has also detected magnetic signals from neuronal action potentials^8^. Extending these capabilities to measurements at multiple sites within living specimens would make it possible to investigate how physical signals vary across cells and evolve over time^9^.

Wide-field ODMR imaging has emerged as a promising approach for multiplexed quantum sensing in living cells. By employing a camera for fluorescence detection, it enables simultaneous interrogation of multiple spatially resolved nanodiamonds under a common microwave excitation sequence^10^. Furthermore, camera-based detection facilitates the integration of advanced optical imaging and spin manipulation strategies, expanding the capabilities of multiplexed quantum sensing^11^. Recently, Cheng^12^ et al. and Cambria^13^ et al. independently combined the structured depletion to enable the manipulation and readout of more than 100 individual NV centers in parallel, and have demonstrated the multiplexed covariance magnetometry. Despite these advances, conventional wide-field illumination lacks intrinsic optical sectioning capability, limiting its application to three-dimensional (3D) quantum sensing.

Confocal microscopy provides optical sectioning capability and enables 3D localization of individual nanodiamonds by rejecting out-of-focus fluorescence. However, conventional confocal ODMR typically interrogates one optically resolved nanodiamond at a time^10^. Mapping several quantum emitters therefore requires sequential positioning and spectral acquisition. This presents a particular sensing challenge in living cells, where nanodiamonds can move relative to the focal volume and the underlying biological state can change between measurements^7, 14^. Furthermore, acquiring an ODMR spectrum requires fluorescence measurements across multiple microwave frequencies, often accompanied by repeated signal averaging to resolve the relatively small spin-dependent fluorescence changes^10^. When extended to volumetric measurements, repeated point-by-point scanning can result in substantial cumulative light exposure, increasing the risk of phototoxicity, perturbation of cellular physiology, and photobleaching of fluorescent labels used to visualize cellular structures^15-17^.

In this paper, we report our work of integrating the light sheet illumination with the wide-field ODMR to solve the challenge of phototoxicity and photostability. A thin sheet of laser illuminates the plane being imaged by a camera on the orthogonal plane. Confining excitation reduces out-of-plane background and limits the unnecessary laser exposure of the surrounding specimen^18-19^. Here, we use a customized Bessel beam light sheet imaging system as the detection platform^19^, and add the microwave amplifications to enable the light-sheet ODMR sensing of multiple NV-containing nanodiamonds within a common field of view. This approach provides a basis for multiplexed quantum sensing in living specimens where sensor motion and cumulative illumination constrain repeated measurements.

## Methods and Materials

### Line Bessel beam light sheet microscope

ODMR measurements were performed on a line Bessel beam light-sheet microscope adapted from our original design^19^. The excitation (Coherent OBIS, 532nm) path used a slit to form a line-shaped beam and an annular mask relayed to the back focal plane of the excitation objective (Mitutoyo, 20x Plan Apo, 0.42 N.A.) to generate the light sheet at the sample. The light sheet had a thickness of 0.5 um and was inclined at 25 degrees relative to the horizontal plane. The fluorescence signal excited by the light sheet was collected by the emission objective (Nikon, 25X CFI APO, 1.10 NA) that is orthogonal to the excitation objective (Figure 1). A sCMOS camera (Hamamatsu Flash 4) was used to acquire the wide-field image. The imaging system has a temperature controllable chamber that can modulate the temperature from 25°C to 32°C.

**Figure 1.**
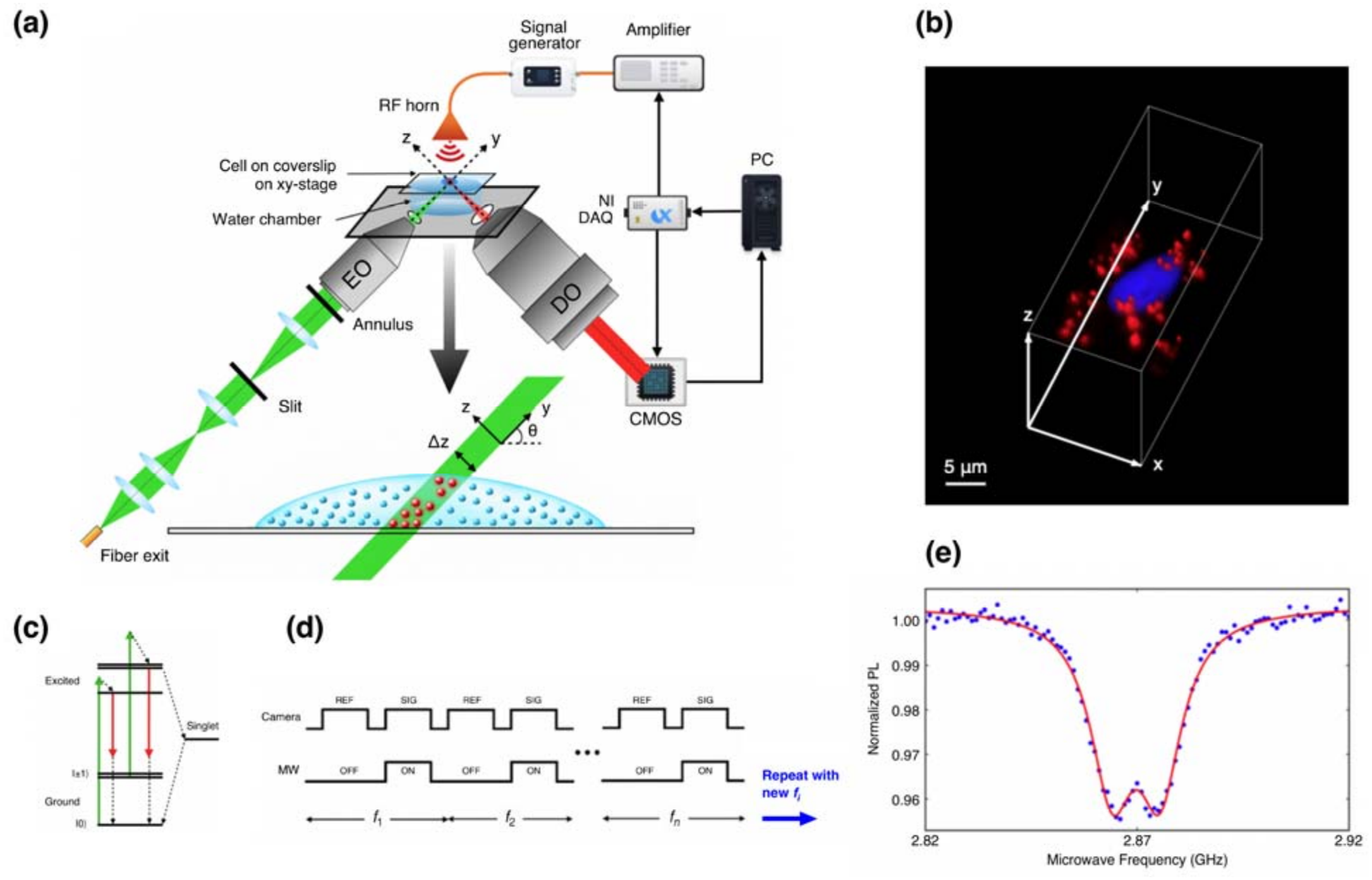
Line Bessel light-sheet microscopy for multiplexed ODMR imaging of NV nanodiamonds. (a). Schematic of the optical and microwave setup. (b). Representative 3D fluorescence image of a U2OS cell acquired with the nucleus (blue, through H2B labeling) and NV nanodiamonds (red). (c). Energy-level diagram of the negatively charged NV center. (d). Timing sequence for wide-field ODMR acquisition. (e). Representative ODMR spectrum from an individual nanodiamond. Blue points show normalized photoluminescence as a function of microwave frequency, and the red curve shows the fit.

### Wide-field imaging

As a comparison to the light sheet ODMR, the conventional wide-field illumination was also developed for the ODMR imaging. A collimated 532 nm laser beam (Spectra Physics, Excelsior, 532 nm) was focused to the back focal plane of an objective (Nikon, APO TIRF, 1.49 N.A.) mounted in an inverted microscope (Nikon T2i), forming a uniform illumination on the sample. The fluorescence signal was collected by the same objective and was filtered with a band-pass filter (semrock, FF01-390/482/532/640-25) before being recorded by a sCMOS camera (Hamamatsu Flash 4).

### Imaging-based ODMR acquisition and analysis

Microwave signals were delivered to the sample through a home-made PCB antenna driven by a function generator (Stanford Research Systems, SG384) through a RF amplifier (mini-Circuits, ZHL-16W-43-S+). The antenna was placed in the close proximity (∼6 mm) to samples with nanodiamonds. The microwave frequency was randomly swept between 2.82 and 2.92 GHz in 1 MHz intervals at 8.0 dBm. At each frequency, one fluorescence frame was acquired with an exposure time of 10 ms, and each frame was acquired with the microwave on and off. The acquisition cycle (from the starting to end RF frequencies) was repeated by 100 times for the enhanced signal to noise ratio. The ODMR spectrum processing and analysis was performed by the home-written algorithms. Briefly, for each nanodiamond, fluorescence was integrated over a region of interest (10X10 pixels), and then corrected for local background, and was normalized to the off-resonance fluorescence. Resonance frequencies, linewidths, and ODMR contrast were fitted by the Lorentz model.

### Nanodiamond preparation

Fluorescent nanodiamonds containing NV centers (Adamasnano, 70nm -COOH, 70nm, <3ppm NV, 1mg/mL in Deionized water) were dispersed in water at a concentration of 0.1 mg/mL. Before deposition, the suspension was sonicated for 30 mins. An aliquot of 50 µL was applied to a glass coverslip (for the wide-field ODMR) and to the parafilm chamber (for the light sheet ODMR), where the sample holders were pre-treated with plasma and chemical agents. The deposition density was adjusted to yield spatially separated fluorescent spots for individual ODMR readout.

### Cell culture

Human U2OS osteosarcoma cells stably expressing histone H2B fused to HaloTag (H2B–HaloTag) were cultured in DMEM medium in a light-sheet imaging chamber. Alexa Fluor 647 (1 pM/mL) was added to the chamber to conjugate the HaloTag to visualize the nuclei. Cells were incubated overnight in DMEM containing fluorescent nanodiamonds at a final concentration of 1 nM/mL, then washed with fresh culture medium to remove excess nanodiamonds. Immediately before light-sheet imaging, the culture medium was replaced with phenol red–free imaging medium.

## Results

### 1. Line Bessel light sheet ODMR imaging

We integrated line Bessel light-sheet illumination with wide-field fluorescence detection to resolve NV nanodiamonds in three dimensions (Fig. 1a). Our light sheet system generates the line Bessel beam sheet with a thickness less than 1 µm (details can be found in Methods and Materials). The linear Bessell sheet (LBS) was inclined at 25° to the horizontal plane, and translating the sample through the sheet yielded a stack of optical sections that can be reconstructed as a three-dimensional (3D) image. In a representative U2OS cell (Fig. 1b), the 3D reconstruction resolved discrete nanodiamond fluorescence spots (red) around the H2B–HaloTag-labeled nucleus (blue).

During the ODMR measurements, samples were parked at a specific position so NV nanodiamonds can be excited and recorded by the camera. We recorded paired microwave-off reference and microwave-on signal frames at each frequency (Fig. 1c,d). A data acquisition unit synchronized laser illumination, camera exposures, and microwave frequency stepping and gating (Fig. 1c). Dividing the signal fluorescence by the paired reference fluorescence yielded a normalized spectrum for each spatially resolved particle in the same image sequence. It should be noted that we utilized a randomized frequency sweeping strategy, other than sequentially increasing/decreasing the RF frequency, in our ODMR acquisition. Such method, together with the RF ON/OFF cycles, would significantly correct the possible signal bias due to the focal drift or thermal fluctuations. The representative spectrum from an individual nanodiamond showed two fluorescence minima near 2.87 GHz, with a maximum signal decrease of approximately 4% relative to the off-resonance baseline (Fig. 1e). These measurements demonstrated that nanodiamond positions and particle-specific ODMR spectra can be obtained on the same light-sheet platform.

### 2. Light sheet illumination offers higher axial resolution and better signal-to-noise ratio (SNR) comparing with the wide-field illumination

We compared line Bessel sheet (LBS) and conventional wide-field (WF) illumination using the same fluorescent nanodiamond sample. Microwave power, excitation power, acquisition timing, and camera exposure were held constant, and the fluorescence intensity of the nanodiamonds was matched between the two modes. We first evaluated the lateral and axial resolution of the two imaging systems. 3D images of individual nanodiamonds showed comparable lateral point-spread functions but a markedly narrower axial response under LBS illumination (Fig. 2a). The axial full width at half maximum decreased from 873 nm under wide-field illumination to 301 nm under LBS illumination, corresponding to a 2.9-fold improvement in axial resolution (Fig. 2b). The Bessel light sheet imaging offers the isotropic spatial resolution in 3D.

**Figure 2.**
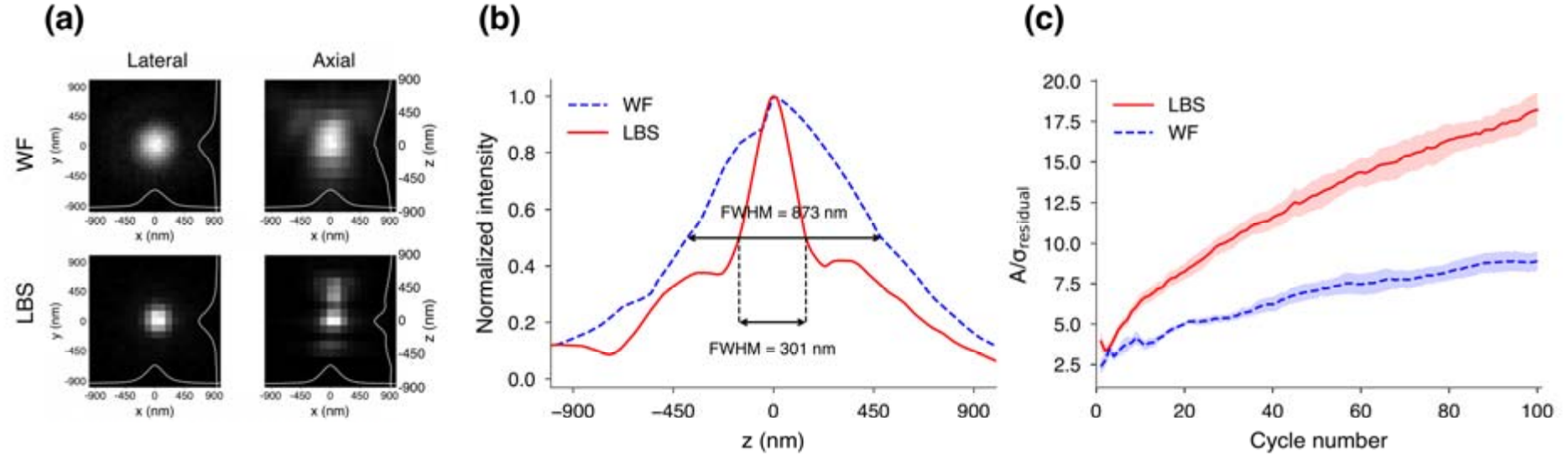
Bessel light-sheet illumination improves axial resolution and ODMR signal-to-noise ratio. (a) Lateral and axial images of a representative NV nanodiamond acquired with wide-field (WF) and line Bessel sheet (LBS) illumination. (b) Normalized axial intensity profiles showing full widths at half maximum of 873 nm for wide-field illumination and 301 nm for the light sheet illumination. (c) ODMR signal-to-noise ratio versus acquisition cycle number for the two illumination methods.

More importantly, we compared the ODMR contrasts of the nanodiamond under the two imaging systems (Fig. 2c). We quantified the signal-to-noise ratio (SNR) of the ODMR contrast as A/*σ*_*residue*_, where A is the contrast obtained from the Lorentzian fit and *σ*_*residue*_ is the standard deviation of the fit residuals (more details of derivation can be found in the Suppl. Materials). The contrast SNR increased with the number of acquisition cycles in both modes, with LBS yielding higher values over most of the measured range (Fig. 2c). After 100 cycles, the contrast SNR reached approximately 18 with LBS and 9 with WF illumination. Thus, LBS illumination yielded approximately twice the ODMR contrast SNR at the same number of acquisition cycles while improving axial sectioning.

### 3. Light sheet ODMR imaging enables the magnetometry in live cells

We next used the Bessel sheet microscope to measure the response of cellular NV nanodiamonds to an external magnetic field. A permanent magnet was positioned near the cell chamber (Fig. 3a). The fluorescence image resolved several bright nanodiamond spots in the cell (Fig. 3b), allowing the ODMR spectra to be extracted from individual nanodiamonds inside the cell. The representative spectra in Fig. 3c show that two fluorescence minima near 2.87 GHz moved farther apart as the magnets getting closer to the cell chamber. The derived axial magnetic field has a magnitude of 0.292, 0.359, and 0.491 mT, respectively. This is consistent with the Zeeman shifts of the spin transition.

**Figure 3.**
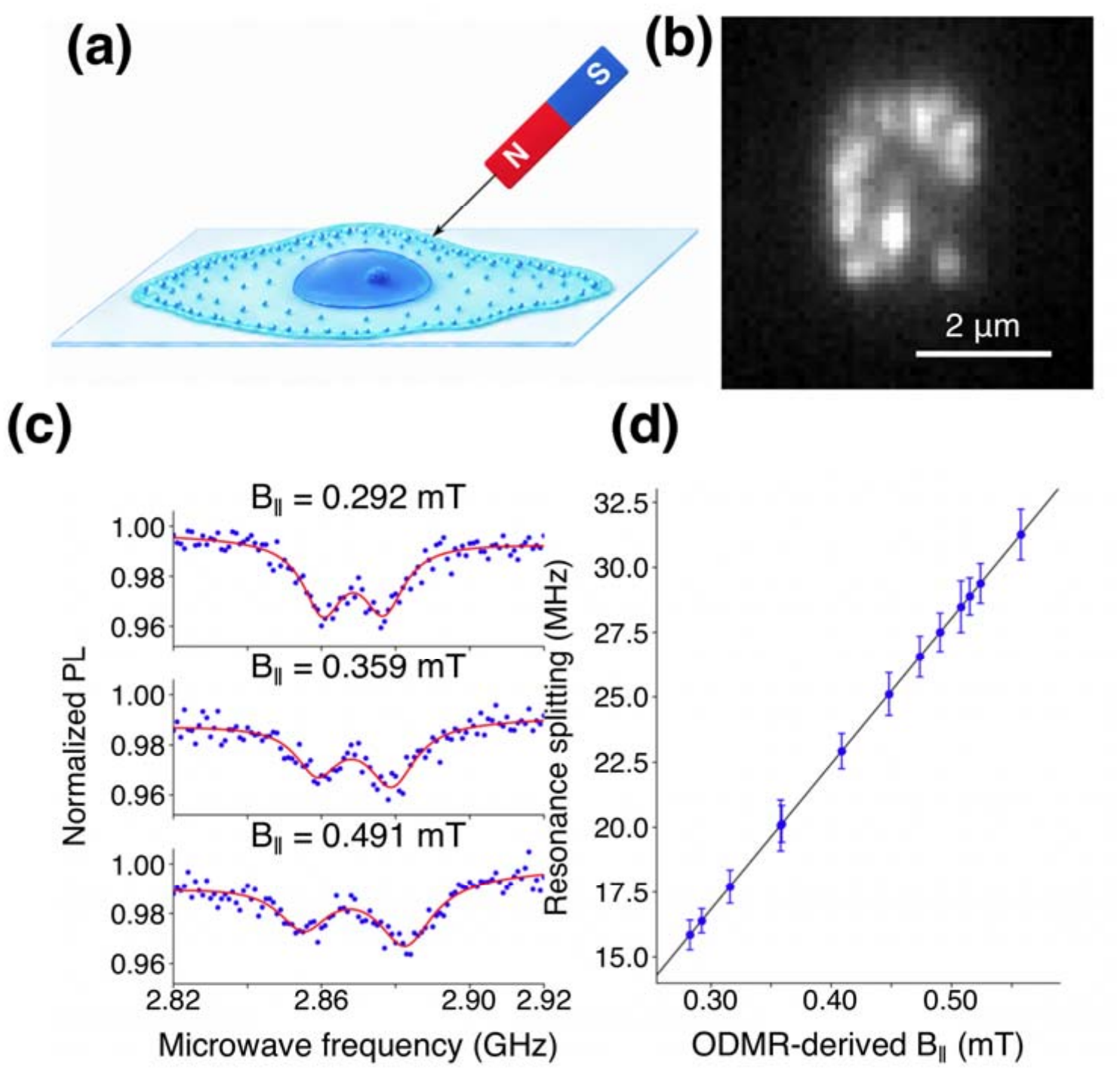
Magnetic-field sensing with NV nanodiamonds in live cells. (a) Schematic of a permanent magnet applying a magnetic field to live cells with nanodiamonds. (b) Representative fluorescence image of the nanodiamonds in a live cell. Scale bar, 2 µm. (c) Normalized ODMR spectra of a nanodiamond under varying magnetic fields. *B*_||_, which is marked in the plot, was derived from the fitting. Blue points show the measurements, and red curves show the fits. (d) Fitted resonance splitting plotted against the ODMR-derived magnetic fields.

The fitted resonance splitting, Δ*f* = |*f*_+_ - *f*_-_|, ranged from approximately 16 to 31 MHz across the measurements (Fig. 3d). In the linear Zeeman regime, the two transitions shift in opposite directions at approximately 28 MHz/mT each, giving a splitting of approximately 56 MHz/mT. Applying this conversion to the measured splittings yielded axial field magnitudes *B*_||_ of approximately 0.28–0.56 mT. Together, the fluorescence images and ODMR spectra show that the light-sheet platform can resolve nanodiamond locations and recover the magnetic-field component along the NV axis from their resonance spectra.

### 4. ODMR-based quantum thermometry monitors the temperature change in live cells

To test whether the light-sheet ODMR could detect temperature changes in live cells, we varied the sample temperature using the microscope’s temperature-controlled chamber (Fig. 4a). The ODMR spectra were acquired from two preparations under the same chamber setup: a cell-free sample containing only nanodiamonds and a sample of live U2OS cells containing nanodiamonds (Fig. 4b).

**Figure 4.**
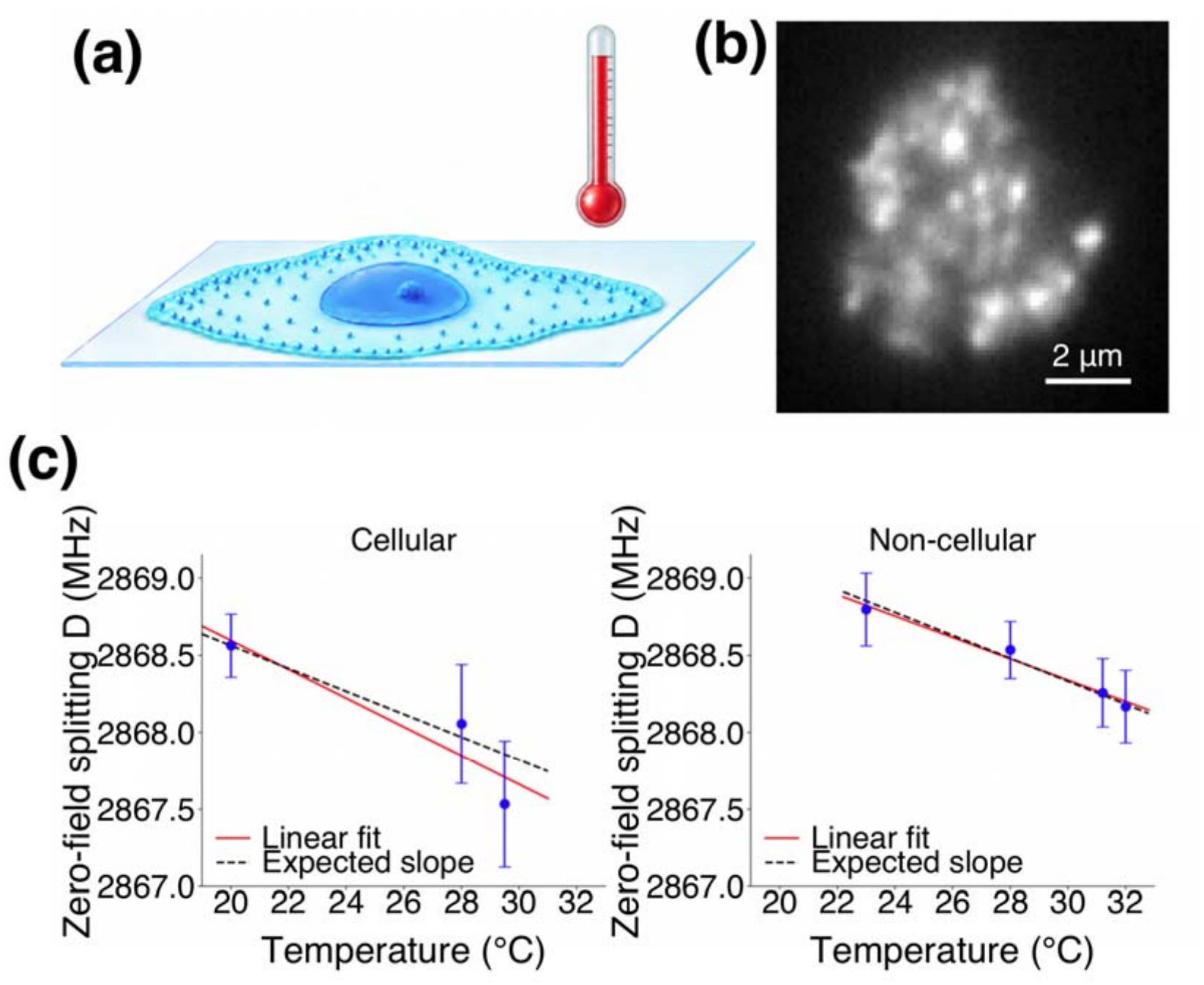
Light sheet thermometry with NV nanodiamonds in live cells. (a) Schematic of a cell with varying environmental temperatures. (b) Representative fluorescence image of the nanodiamonds in a live cell. Scale bar, 2 µm. (c) The dependence of the zero-field splitting value, D, on the temperature change. Left: cells with nanodiamonds; right: nanodiamond only.

NV nanodiamond thermometry relies on the temperature dependence of the ground-state zero-field splitting, D. The measured D decreased with increasing chamber temperature in both preparations (Fig. 4c). The cell-free linear fit closely followed the expected temperature dependence. The cellular measurements showed a corresponding downward trend with greater uncertainty. Both samples demonstrated a decrease of the D values with the temperature with a rate around 82 kHz/°C, which agrees with other reported findings^20-22^. All together, these results demonstrate that the light-sheet ODMR platform can detect the response of intracellular nanodiamonds to externally imposed temperature changes in live U2OS cells.

## Discussions and Conclusions

We integrated optically detected magnetic resonance (ODMR) with line Bessel light-sheet microscopy to measure the spin resonances of multiple nitrogen-vacancy (NV) nanodiamonds within a single field of view. Our approach extends the current capabilities of wide-field camera-based ODMR by combining parallel ODMR readout with optical sectioning, which helps distinguish probes at different depths in a cellular sample^10, 12-13^. More interestingly, we found that this combination can further enhance the detection sensitivity of the NV magnetometry. Under matched experimental conditions, we have found that the light sheet illumination outperformed the wide-field illumination in the detection of the ODMR contrast. The improvement is consistent with rejection of out-of-focus fluorescence and suggests that fewer cycles could suffice to reach a target spectral quality.

By confining excitation near the imaging plane, it can reduce unnecessary light exposure and thereby limit phototoxicity. The higher ODMR signal-to-noise ratio also suggests that fewer acquisition cycles may be needed to reach a given spectral precision. Together with parallel readout and axial sectioning, these advantages provide a route toward three-dimensional magnetometry, in which magnetic-field projections are measured at the locations of individual nanodiamonds throughout a cell. The platform reads multiple probes in parallel within each optical section, while volumetric measurements still require sequential stage positions and microwave frequency sampling. Targeted sampling near the resonances and tracking of individual nanodiamonds across acquisitions could improve temporal resolution in moving cells. Establishing the measurement precision at a defined acquisition time and light dose will help determine which intracellular magnetic or thermal changes can be resolved with this approach.

Although the light sheet ODMR has improved sensitivity and reduced the acquisition time, the current ODMR acquisition still takes several minutes, during which mechanical vibrations, sample drift, and intracellular motion can change the fluorescence collected from individual nanodiamonds. To suppress these artifacts, we acquire a microwave-on frame and a microwave-off reference frame in close succession at each frequency. Normalizing each signal to its paired reference reduces fluctuations shared by the two frames, while motion between frames or across the full sweep can still affect the recovered spectrum. The paired acquisition increases the number of frames, and sampling multiple optical sections adds further acquisition time. The further improvement would include the development of new acquisition strategies that can enable the faster frequency sampling and leveraging the particle tracking that could help extend the method to dynamic measurements in live cells.

## ACKNOWLEDGEMENTS

This work was supported by National Science Foundation (NSF 2503230). The funding sources did not play a role in the writing of the manuscript. We acknowledge the Light Innovation Technology USA for the help on the instrumentation and technical support.

